# Binding affinities inform whole-brain drug distribution profiles in antipsychotics

**DOI:** 10.64898/2026.12.24.776621

**Authors:** Benjamin Hänisch, Dirk Wildgruber, Tobias Kaufmann, Sofie L. Valk

## Abstract

Antipsychotics are effective drugs in treating psychotic symptoms in schizophrenia, but their mechanism of action on a neurobiological level is still incompletely understood. Here, we combined the multidimensional molecular affinity profiles of 26 efficacious antipsychotics with the distribution of neurotransmitter receptors and transporters in the human brain to predict regional drug binding strengths in the cortex and subcortical structures. We thoroughly contextualised these neuroanatomical drug distribution profiles using resting-state fMRI-based functional and cytoarchitecturally-based structural cortical characteristics, meta-analytical functional activation patterns, and schizophrenia-associated morphological changes. We discerned two groups of antipsychotic drugs, of which one showed high binding strengths in the limbic network, cortices of dysgranular laminar architecture and the paralimbic cytoarchitectural class, while the other showed high binding strengths in cortices of Eulaminate I laminar architecture and default mode and control networks. The majority of drug distribution profiles showed statistically significant correlations to schizophrenia-associated cortical thinning. Finally, we found an association between a clinical efficacy-tolerability trade-off and the sensory-to-association axis of cortical organization. Our results present a thorough and novel neuroanatomical perspective on antipsychotics.

## Introduction

Schizophrenia is a severely debilitating psychiatric disorder characterized by psychotic symptoms, such as delusions and hallucinations, which are often accompanied by other symptoms (e.g. negative symptoms, cognitive symptoms, disorganization, affective symptoms, catatonia and other motor symptoms) (1). Next to causing considerable individual suffering, it is a relevant public health factor as one of the leading global causes for psychiatric hospitalization (2,3). Pharmacological treatment with antipsychotic drugs can effectively reduce psychotic symptoms in two thirds of patients and is an essential part of guideline-based care (4). While the currently existing drugs are effective in principle, three interlinked major issues complicate their clinical use: First, predictors of individual substance-specific treatment response are lacking, making large population-based studies into the effectiveness of different antipsychotic drugs a powerful but limited guideline of drug selection (5,6). Second, and equally important, the same holds true for side-effects of antipsychotic medication, which can themselves drastically impact the patient’s quality of life and are an important factor in inadherence to prescribed medication (7), thereby contributing to symptom relapse and treatment failure (8). Third, while differences in efficacy between substances are minor, severity and nature of side-effects vary considerably, leading to the unsatisfactory situation that drug selection should be majorly guided by side-effects to be avoided instead of specific treatment effects to be achieved (9).

The above factors are in part grounded in the incomplete understanding of neuromodulator-related pathomechanisms of schizophrenia and treatment mechanisms of antipsychotics, both of which have been tightly coupled in past research efforts. The dopamine hypothesis, which poses that hyperactivity in dopaminergic mesolimbic pathways causes positive symptoms, while hypoactivity in dopaminergic mesocortical pathways causes negative and cognitive symptoms, is based on the effectivity of pharmacological D2 dopamine receptor blockade in treating positive symptoms (10,11). Findings like the observation of increased striatal dopamine synthesis in drug-naïve patients (12) which is predictive of treatment response to antipsychotic medication (13), indicate an important role of the dopamine system in schizophrenia. However, current evidence suggests that aberrations in dopamine signaling might be a common downstream effect of different and more complex etiological factors rather than an etiological entity in themselves (14–16). Furthermore, involvements of serotonin signaling in the genesis of schizophrenia have also been discussed. Agonism at 5-HT2a metabotropic serotonin receptors is thought to be responsible for psychosis-like psychedelic effects of classic hallucinogens (17), and affinities to metabotropic serotonin receptors are candidate pharmacological mechanisms for improved treatment of negative symptoms and fewer motor side effects in atypical antipsychotics (18). More recent theories highlight glutamatergic or GABAergic dysfunction in schizophrenic syndromes (19,20).

Overall, there is evidence for the dysregulation of multiple neuromodulatory systems in schizophrenia, but how exactly such disturbances contribute to disease mechanisms in schizophrenia and individual expression of symptoms, and what relevance they may hold in pharmacological treatment, is unclear. Together with the multi-receptor affinities of a considerable subset of antipsychotic drugs, this circumstance warrants an unbiased look at the involvement of different neurotransmitter systems in the treatment of schizophrenia. Therefore, in this work, we take a more detailed look at the pharmacodynamic properties of antipsychotics and their relationships to the neurobiological substrate. Using an open-access repository of Positron Emission Tomography (PET)-derived neurotransmitter transporter and receptor molecule (NTRM) densities (21) and multidimensional molecular affinity profiles sourced from the Psychoactive Drug Screening Program’s Ki Database (KiDB) (22), we combine the brain’s underlying chemoarchitecture with NTRM affinities of 26 commonly used antipsychotics with well-characterised clinical profiles (5).

This lets us predict cortical and subcortical maps of relative binding strengths, or drug distribution profiles, for these drugs, enabling us to investigate the drugs’ properties in MRI imaging spaces and to contextualize them through neuroanatomical features, such as functionally defined brain atlases (23) and cortical cytoarchitectural properties (24,25). We furthermore put the distribution profiles in context with imaging-derived morphological changes associated with schizophrenia (26) to investigate whether antipsychotic drug distribution profiles coincide with disease-associated structural alterations, and relate them to meta-analytical topic-based functional activation maps to investigate potential implications of drug binding for specific cognitive processes (27). Finally, we use the drug distribution profiles to establish a link between cortical functionality and clinical efficacy and tolerability outcomes derived from a large-scale network meta-analysis (5).

## Methods

### Affinity profile generation

To generate molecular affinity profiles, we sourced inhibition constants from KiDB, an open-access repository that collects published inhibition constants (https://pdspdb.unc.edu/databases/kidb.php) (22). Only Ki values from sources flagged as ‘human’ were used. For each substance-NTRM interaction, the median of reported Ki values was calculated across studies after excluding studies that reported insignificant associations, which we defined as nanomolar Ki > 10 000, resulting in a cap of nanomolar Ki at 10 000, which was also used to represent missing data. Substance selection was based on a meta-analysis on efficacy and tolerability of 32 oral antipsychotics for the acute treatment of adults with multi-episode schizophrenia (Huhn et al., 2019). We excluded six substances due to insufficient inhibitory constants being present in the database (Clopenthixol, Flupentixol, Levomepromazine, Penfluridol, Perazine and Zuclopenthixol). Paliperidone affinities were taken from an original publication about a study with paliperidone depot medication (28), and Asenapine affinities were sourced from the PubChem database. The final table of Ki values is available in **Supplementary Table 1.**

### PET data preparation and antipsychotic distribution profile generation

To assess neurotransmitter transporter and receptor molecule (NTRM) densities in the brain, we leveraged a collection of open-access PET maps from healthy participants (21). We performed PET data preparation similar to a previous description (29) - briefly, the PET density maps were parcellated to 400 regions based on the Schaefer parcellation (30) to obtain cortical parcels, and subcortical regions were extracted using freesurfer, or aseg-based, subcortical regions of interest (31). Following original author recommendations, we extracted data from surface-projected receptor density maps for 5-HTT, 5-HT1B, 5-HT1A and 5-HT2A (32). Weighted averages were generated when multiple studies per radiotracer were available. The resulting parcel-wise or subcortical regions-wise intensity values were z-score normalized per tracer, where cortical and subcortical compartments were treated separately. Per region of interest and NTRM, this results in a value that quantifies the density of that NTRM relative to all other regions.

To subsequently calculate the anatomical antipsychotic distribution profiles, the following NTRM were used, as both inhibition constants as well as PET density maps were available for them: 5-HTT, 5-HT1A, 5-HT1B, 5-HT2A (32); 5-HT6 (33); D1 (34); D2 (35); DAT (36); NET (37); M1 (38) and H3 (39). For each substance, a unit-less value *a* per region was calculated as

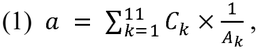

with *C* and *A* being one-dimensional arrays representing the same NTRM’s density (*C*) and Ki value (*A*) at location *k*. For each parcel, the value *a* represents the predicted binding strength of the investigated drug based on that region’s relative NTRM densities and the affinity profile of the drug in question.

### Functional network and cytoarchitectural decoding

To contextualize cortical antipsychotic distribution profiles, we leveraged (1) the ‘Yeo-Krienen networks’ (23), a resting-state fMRI-based partition of the cortex into seven functional networks, (2) a theoretical framework of four cytoarchitectural classes that describe a sensory-fugal gradient linked to cognitive processing complexity (25), and (3) a cortical partition into six cortical types based on variations in laminar architecture (24,40,41) on the parcel level.

### Meta-analytical functional decoding

To assess the relationship between antipsychotics’ cortical drug distribution profiles and localized brain function, we employed the meta-analytic Neurosynth approach, which associates fMRI-based activation maps with a set of verbal terms in a database of publications (42). Using Nimare, we calculated topic-based activation maps of the Neurosynth v5-50 topic release (https://neurosynth.org/analyses/topics/v5-topics-50/), a set of 50 topics extracted from the abstracts in the full Neurosynth database as of July 2018 using Latent Dirichlet Analysis (27) to generate meta-analytical topic-based maps of functional brain activation We projected continuous, non-thresholded activation maps to the surface and performed Spearman rank correlations with surface-projected drug distribution profiles.

### Clustering

We performed clustering of antipsychotic substances based on parcel-wise z-scored predicted relative binding values using *k*-means clustering. Silhouette coefficients, defined as 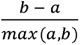, where *a* is the mean intra-cluster distance and *b* is the mean nearest-cluster distance, were used to investigate the quality of clustering solutions using two to five centroids.

### ENIGMA data

To investigate the relationships between disease-associated alterations in cortical and subcortical morphology and antipsychotic distribution profiles, we employed multisite summary statistics of cortical thickness and subcortical volume variations between schizophrenia patients and healthy controls reported in the form of Cohen’s *d*, denoting covariate-adjusted case-versus-control differences in across-site random-effects meta-analyses, published by the ENIGMA Consortium (43) and sourced through the publicly available enigma toolbox python package (44). The raw data was handled and preprocessed at each site according to standardized ENIGMA quality control protocols (see http://enigma.ini.usc.edu/protocols/imagingprotocols). Summary statistics were derived from adult samples.

### Partial least squares analysis

We used Canonical Partial Least Squares (PLS) analysis to examine the relationships between the functional anatomy of drug distribution profiles and clinical efficacy and tolerability outcomes in antipsychotics. To assess clinical efficacy and tolerability of antipsychotics, we extracted effect sizes, which were either reported as mean difference, standardized mean difference or risk ratio in comparison to placebo, from (5), a network meta-analysis. Canonical PLS was chosen as it establishes relationships between antipsychotics’ different properties through reducing two sets of associated variables, which we subsequently refer to as X (denoting the correlation coefficients between meta-analytical topic-based functional activation maps and antipsychotic distribution profiles) and Y (denoting antipsychotics’ clinical efficacy and tolerability from the network meta-analysis by Huhn and colleagues (5)) into smaller sets of orthogonal latent components that maximize the covariance between them. Meta-analytical clinical outcomes with more than 35% missing data across drugs were excluded, and remaining missing values were imputed with the respective outcome’s mean across substances. Before model fitting, both X and Y matrices were normalized through z-scoring.

We performed separate PLS fits with three to five pre-specified component numbers and assessed the statistical significance of each respective component using permutation testing (1 000 permutations): in each permutation iteration, we randomly shuffled the rows of Y, which breaks the X–Y association, and followed up with model refitting. This generates a null distribution of canonical correlations per component. To subsequently calculate a permutation p-value per component, we assessed the proportion of canonical correlations from the null distribution whose absolute value equaled or exceeded the observed value. Components with permutation p-value < 0.05 were considered statistically significant.

### Null models and statistical significance testing

To assess statistical significance when comparing between brain maps, we employed two autocorrelation-preserving methods implemented in the brainspace python package (45) (https://github.com/MICA-MNI/BrainSpace). When comparing surface-projected data, we applied spin permutation (46), a random-angle spherical rotation of surface-projected data points, to generate 1000 randomly permuted brain maps. Vertex values of the medial wall, and vertex values that were either rotated into the medial wall or onto the surface from the medial wall were discarded for each original and permuted map. For subcortical structures, we employed variogram matching to generate 1000 spatial autocorrelation-preserving surrogate maps (47). The randomly permuted, autocorrelation-preserving maps were used to calculate permutation p-values through assessing the proportion of absolute correlation strengths with permuted maps exceeding the true observed absolute correlation strengths.

## Results

As a first analytical step, we investigated the cortical drug distribution profiles of antipsychotics. To these maps, we used receptor and transporter affinities per drug as weights in a weighted sum of relative receptor and transporter density values per parcel to obtain a unit-less value that allows for inter-regional within-substance comparison of predicted relative binding strengths (see **Methods**). The cortical drug distribution profiles of all substances can be found in **Supplementary Figure 1**. Throughout the manuscript, we will display the drug distribution profiles generated in this manner of Haloperidol, as a representative of typical antipsychotics, and Olanzapine, as a representative of atypical antipsychotics, in the main figures. Both substances showed distinct heterogeneous distribution profiles across the cortical surface (**Figure 1A**). Olanzapine predicted relative binding was stronger in the temporal lobe (except the temporal pole and parahippocampal cortex as areas of lower predicted relative binding strengths), precuneus and prefrontal cortex, and weaker in the central lobule. Haloperidol showed higher predicted relative binding strengths in the insular cortex and in the temporal lobe, and lower predicted relative binding strengths in the remaining cortex, with a steeper gradient between high and low predicted relative binding strengths than Olanzapine.

**Figure 1.**
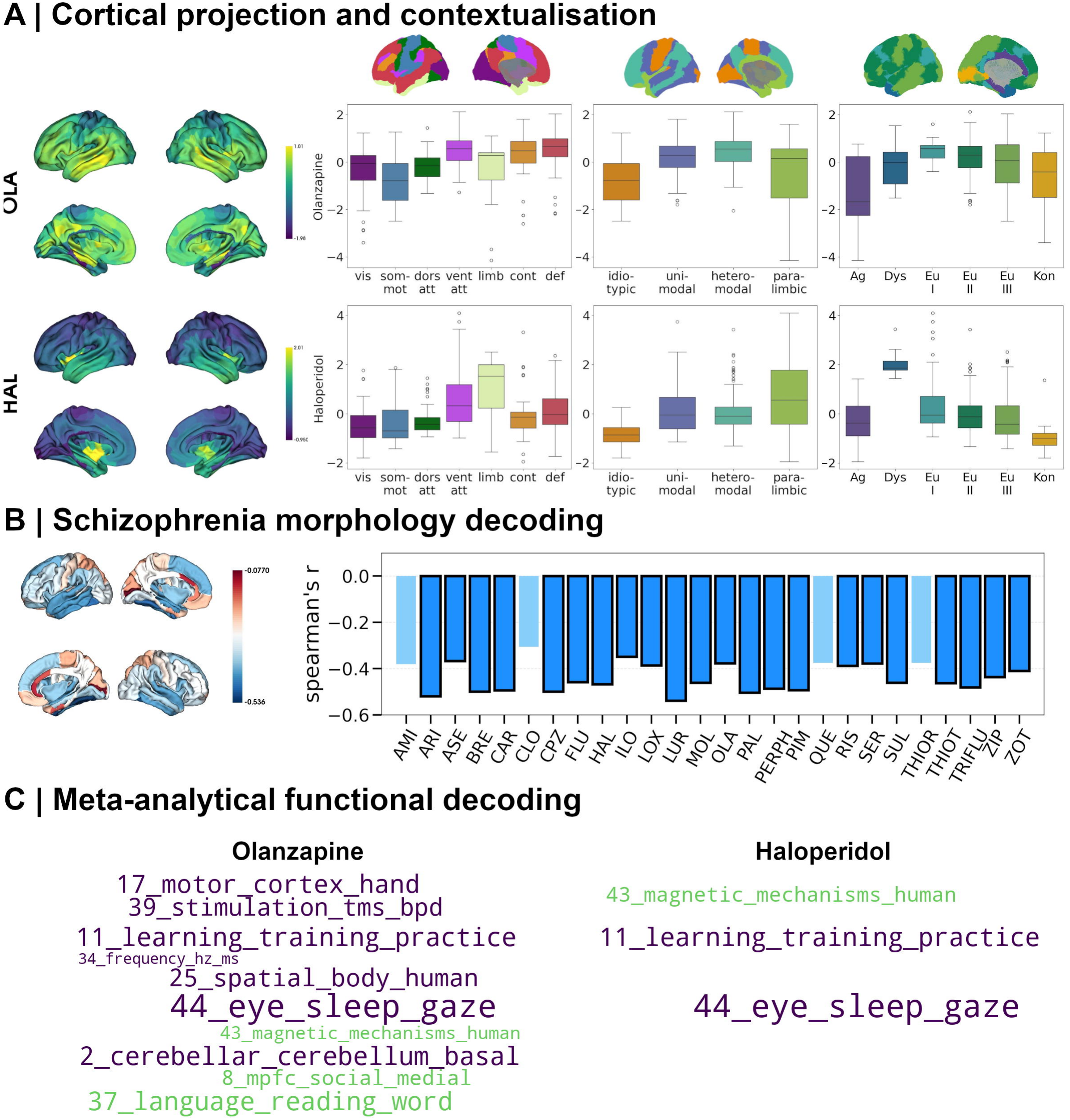
Projection, contextualization and decoding of cortical predicted relative binding profiles of antipsychotics. A: Projection of Haloperidol and Olanzapine on the cortical surface, and display of predicted relative binding strengths across functional networks (left boxplots), cytoarchitectural classes (middle boxplots) and cortical types (right boxplot). B: Cortical display (left) and Spearman rank correlations of schizophrenia-associated cortical thickness alterations to antipsychotics’ predicted relative binding profiles (right). Light blue bars indicate no statistical significance, dark blue bars with black borders indicate FDR-corrected statistical significance at α = 0.05. AMI: Amisulpride, ARI: Aripiprazole, ASE: Asenapine, BRE: Brexpiprazole, CAR: Cariprazine, CLO: Clozapine, CPZ: Chlorpromazine, FLU: Fluphenazine, HAL: Haloperidol, ILO: Iloperidone, LOX: Loxapine, LUR: Lurasidone, MOL: Molindone, OLA: Olanzapine, PAL: Paliperidone, PERPH: Perphenazine, PIM: Pimozide, QUE: Quetiapine, RIS: Risperidone, SER: Sertindole, SUL: Sulpiride, THIOR: Thioridazine, THIOT: Thiothixene, TRIFLU: Trifluoperazine, ZIP: Ziprasidone, ZOT: Zotepine. C: Nominally statistically significant Spearman rank correlations of Olanzapine and Haloperidol with meta-analytical topic-based activation maps. Green indicates positive correlation, purple indicates negative correlation, font size scales with correlation strength.

To gain a better understanding of potential neurobiological implications of these patterns, we investigated the distribution of predicted relative binding strengths across three neuroanatomical modes that partition the cerebral cortex in informative manners: Resting-state functional MRI-derived functional networks (23), cytoarchitectural classes describing a sensory-fugal gradient of cognitive processing complexity (25), and laminar architecture-derived cortical types (24). Olanzapine showed higher predicted relative binding values in the ventral attention, control and default mode networks and cortices of Eulaminate I and II laminar architecture and the heteromodal cytoarchitectural class. Haloperidol showed higher predicted relative binding values in the limbic network and cortices of dysgranular laminar architecture and the paralimbic cytoarchitectural class.

To assess whether Haloperidol and Olanzapine differ significantly with regards to their distribution of predicted relative binding strengths across anatomical measures, we compared z-scored median differences across functional networks, cytoarchitectural classes and cortical types against a spin permutation-based null distribution of median differences across the respective measures (n=1000 permutations). In cortices of the paralimbic cytoarchitectural class, Haloperidol showed a False Discovery Rate (FDR)-corrected significantly higher median predicted relative binding strength (0.644) than Olanzapine (0.238) (p_FDR_ < 0.05).

Visually inspecting the cortical projections of drug distribution profiles suggested some correspondence, but not complete overlap, of trends in cortical patterning to the typical/atypical distinction of antipsychotics. To further investigate this potential disparity, we performed correlational (**Supplementary Figure 2A**) and *k*-means clustering analyses (**Supplementary Figure 2B**) of cortical drug distribution profiles, where both the distribution of correlation strengths as well as the sampled *k*-means centroid space, evaluated through silhouette scores (**Supplementary Figure 2C**), suggested that cortical drug distribution profiles separate antipsychotics into two groups. The first group, which Haloperidol belonged to, contained Amisulpride, Aripiprazole, Brexpiprazole, Cariprazine, Fluphenazine, Lurasidone, Molindone, Perphenazine, Pimozide, Quetiapine, Sulpiride, Thioridazine, Thiothixene and Trifluoperazine. The second group, which Olanzapine belonged to, contained Asenapine, Clozapine, Chlorpromazine, Iloperidone, Loxapine, Paliperidone, Risperidone, Sertindole, Ziprasidone, and Zotepine. We investigated whether the differences discerned between Haloperidol and Olanzapine were also discernible across the drug distribution profile-defined groups by comparing the differences between per-group mean predicted relative binding strengths across parcels using the same methodology. We found significant median differences (p_FDR_ < 0.05) between per-group mean predicted relative binding strengths in cortices of the paralimbic cytoarchitectural class (Haloperidol group: 0.65; Olanzapine group: 0.18) and Eulaminate I laminar architecture (Haloperidol group: 0.08; Olanzapine group: 0.46). The data-driven grouping therefore confirmed the visual intuition that the typical/atypical distinction only partially overlaps with cortical drug distribution profile signatures.

Following the neuroanatomical contextualization and systematization analyses, we investigated potential overlaps between the neurobiological signatures of antipsychotic action and schizophrenia through correlating antipsychotics’ distribution profiles with schizophrenia-associated cortical thickness alterations from a large meta-analytical cohort (26) **(Figure 1B)**. Except for Amisulpride, Clozapine, Quetiapine and Thioridazine, all substances showed FDR-corrected significant negative Spearman rank correlations, ranging from r = −0.54 for Lurasidone to r = −0.37 for Asenapine. As cortical thinning is the main morphological alteration in schizophrenia, these correlations suggest high predicted relative binding strengths in regions with pronounced cortical thinning.

Furthermore, we were similarly interested in functional implications of drug distribution profiles. To this end, we performed correlational analyses between fifty meta-analytical topic-based cortical functional activation maps (27) and cortical predicted relative binding strengths (**Figure 1C**). Both substances showed some nominally statistically significant correlations. Olanzapine correlated negatively with sensory-motor related topics (topics 2, 17, 39, 44) and positively with frontal association topics (topics 8, 37). Haloperidol correlated negatively with a visual topic (topic 44) and otherwise with two unspecific topics (topics 11, 43).

Next, we investigated the predicted relative binding profiles of antipsychotics across subcortical nuclei and the hippocampus (**Figure 2A**). Olanzapine shows higher values in accumbens nucleus and putamen, and lower values in caudate, pallidum and thalamus. Haloperidol shows higher values in putamen, caudate and accumbens nucleus and lower values in the hippocampus. These patterns are to a greater extend discernible across the previously defined respective substance groups. Notable exceptions are Brexpiprazole and Cariprazine, which show higher values in hippocampus and amygdala and lower values in caudate.

**Figure 2.**
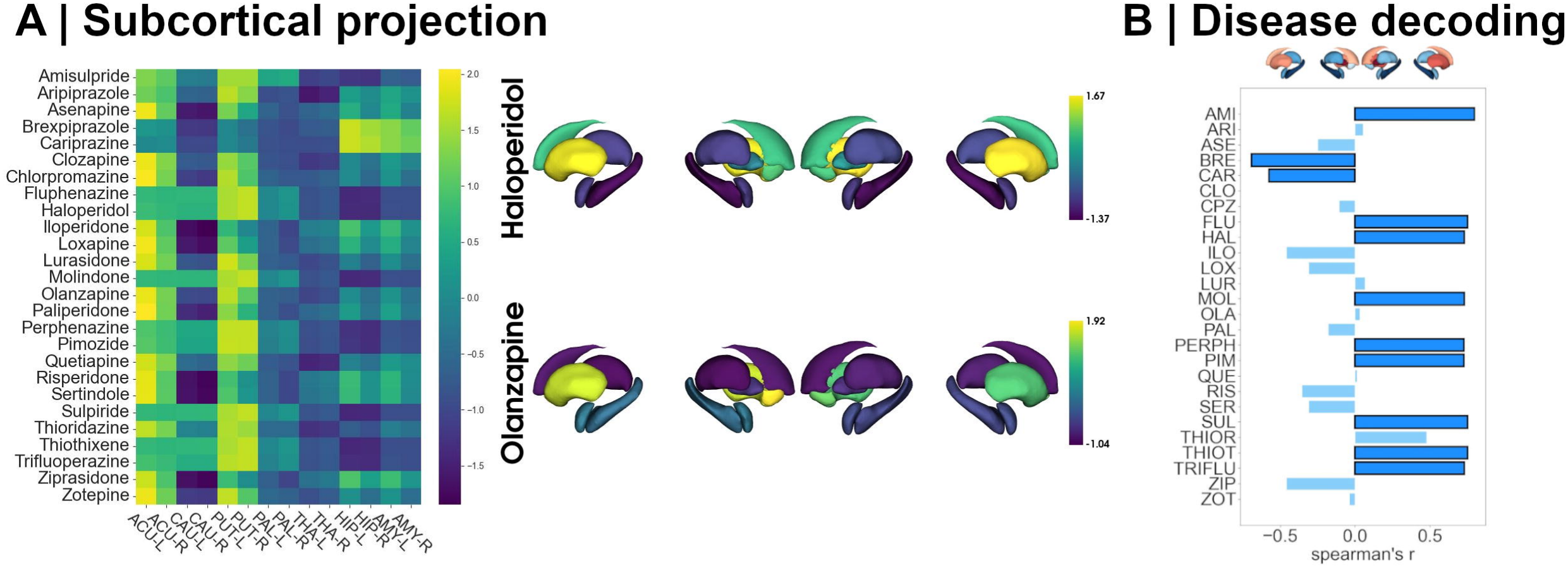
Projection and decoding of subcortical predicted relative binding profiles of antipsychotics. A: Heatmap display of predicted relative binding strengths in subcortical structures of all investigated antipsychotics (right), and projection to subcortical structures for Haloperidol and Olanzapine (left). ACU: Accumbens nucleus, CAU: Caudate nucleus, PUT: Putamen, PAL: Pallidal globe, THA: Thalamus, HIP: Hippocampus, AMY: Amygdala. B: Subcortical display (top) and Spearman rank correlations to predicted relative binding profiles (bottom) of schizophrenia-associated subcortical volume alterations. Light blue bars indicate no statistical significance, dark blue bars with black borders indicate False Discovery Rate (FDR)-corrected statistical significance at α = 0.05.

Following, we performed Spearman rank correlations between subcortical predicted relative binding profiles and schizophrenia-associated subcortical volume alterations (48) (**Figure 2B**). We found FDR-corrected statistically significant positive correlations for Amisulpride, Fluphenazine, Haloperidol, Molindone, Perphenazine, Pimozide, Sulpiride, Thiotixene and Trifluperazine, and FDR-corrected statistically significant negative correlations for Brexpiprazole and Cariprazine, ranging from r = −0.69 for Brexpiprazole to r = 0.80 for Amisulpride.

Finally, we were interested in probing for relationships between functional implications of antipsychotics’ drug distribution profiles and their realized clinical effects in treating schizophrenia. To this end, we gathered clinical efficacy and tolerability outcomes for all substances from an authoritative network meta-analysis (5), and performed Canonical Partial Least Squares analysis between these clinical outcomes (Y) and the correlation coefficients between cortical predicted relative binding strengths and meta-analytical topic-based functional activation maps (X). After permutation testing, the second canonical component with canonical correlation strength of 0.725 that explains 8.9% of variance in the X-matrix and 15.4% of variance in the Y-matrix (**Figure 3A**) was statistically significant. To further dissect the established relationship, we investigated the functional and clinical loadings of the significant component (**Figure 3B**).

**Figure 3.**
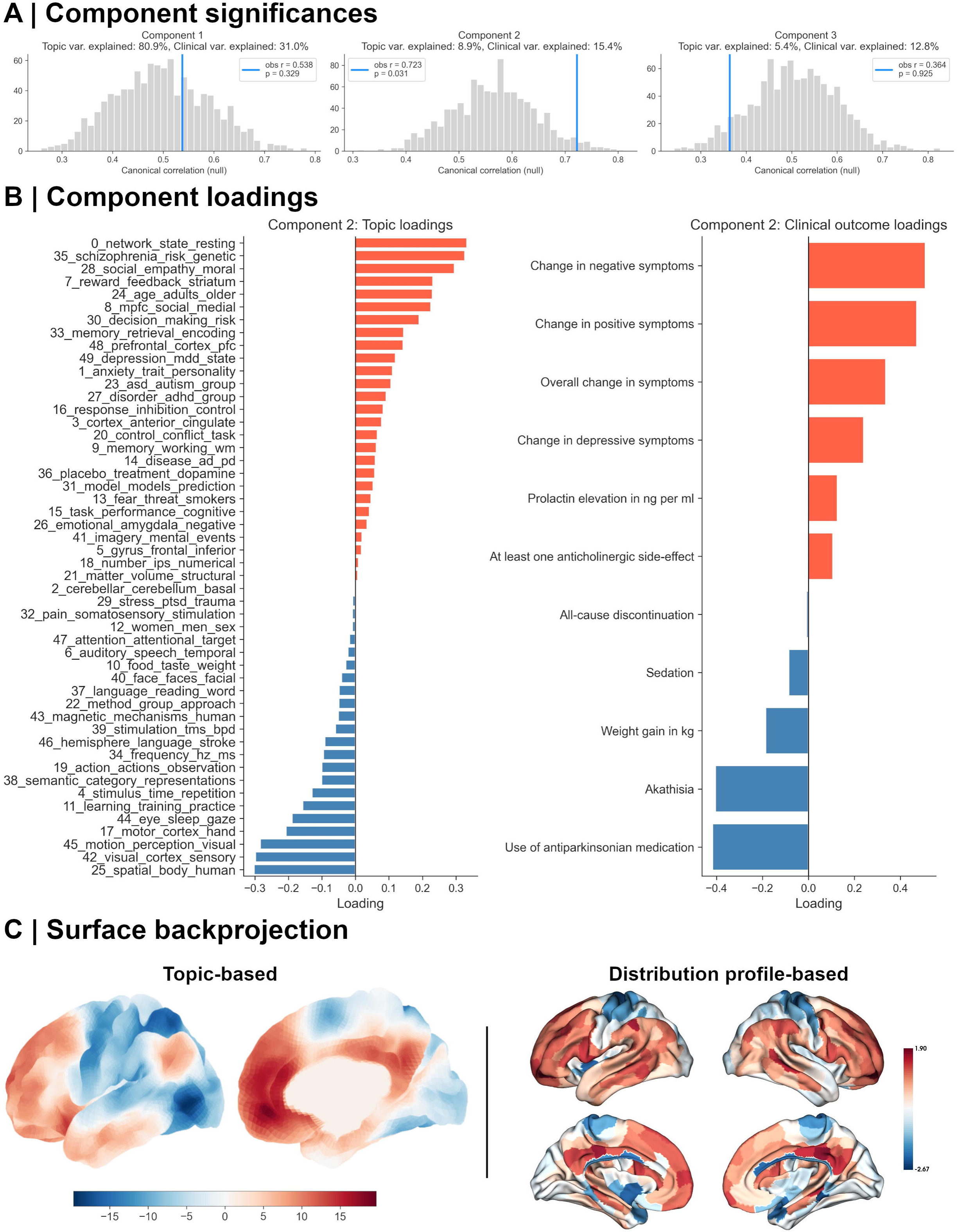
Partial least squares regression of predicted relative binding profile correlations with meta-analytical topic-based functional activation maps and clinical efficacy and tolerability outcomes. A: Significances of three PLS-derived components. Only Component 2 is statistically significant B: Loadings of functional topic correlations and clinical efficacy and tolerability parameters on Component 2. Positive loadings are displayed in red, negative loadings are displayed in blue. C: Backprojection of the significant component to the cortical surface as a sum of component loading-weighted topic-based activation maps (left) and as a sum of component score-weighted drug distribution maps (right).

On the functional side, sensorimotor functions load negatively, and higher-order functions load positively. On the clinical side, “Use of antiparkinsonian medication”, “Akathisia”, ‘Weight gain in kg”, “Sedation” and “All-cause discontinuation” load negatively, and “Change in negative symptoms”, “Change in positive symptoms”, “Overall change in symptoms”, “Change in depressive symptoms”, “Prolactin elevation in ng per ml” and “At least one anticholinergic side-effect” load positively. To get a better understanding of the neuroanatomical patterns that underlie this significant component, we projected it back to the cortical surface through summing component-loading-weighted topic-based activation maps to obtain a functional topic-based cortical projection (**Figure 3C**). Positive loadings mainly projected to the prefrontal cortex, the precuneus, the cingulate and supramarginal gyri and the inferior anterior temporal lobe, which are primarily understood as association cortices, while negative loadings mainly projected to the central lobule, the occipital pole and the superior anterior and posterior inferior portions of the temporal lobe, which mainly fulfill sensory-motor functions. To check for backprojection technique effects, we repeated the analysis using a sum of component score-weighted drug distribution maps, which yielded largely similar results, but notably projects the negative loadings of the component additionally to the anterior insula, orbitofrontal cortex and pericallosal parts of the cingulate gyrus, which are all involved in limbic functionality (**Figure 3C**).

We furthermore explored the neuroanatomical projections of the first component. While it establishes no statistically significant relationship between the X and Y matrices, it explains a considerable amount of variance within the X-matrix at 80.9% (**Supplementary Figure 3**). The first, non-significant component differentiated the medial temporal pole, parahippocampal gyri and the superior parts of the central lobule from the remaining cortex.

## Discussion

In this work, we describe whole-brain predicted relative binding profiles of 26 efficacious antipsychotic drugs and thoroughly contextualise them using multiple neuroanatomical measures. Cortical drug distribution profiles distinguished two substance groups that differ significantly with regards to their median predicted relative binding strengths in Eulaminate I cortices and the paralimbic cytoarchitectural class. Most antipsychotics correlated significantly negatively with schizophrenia-associated cortical thickness alterations, and a smaller subset correlated significantly positively with schizophrenia-associated subcortical volume alterations. Finally, we found a significant latent dimension that related their functional anatomical characteristics to clinical efficacy and tolerability.

Our whole-brain investigation of antipsychotics’ drug distribution profiles showed two distinguishable neuroanatomical patterns across drugs: One group of antipsychotics, represented by Haloperidol, showed higher predicted relative binding values in the limbic functional network and dysgranular and paralimbic cortices. In the striatum, they tended towards higher values in putamen than in caudate and accumbens. The other group, represented by Olanzapine, showed more homogeneous cortical drug distribution profiles with higher values in control and default networks and heteromodal and Eulaminate I cortices. In the striatum, they tended towards higher values in accumbens and putamen than in caudate, while both groups showed low values in the pallidal globe and thalamus. Importantly, the two distinguishable neuroanatomical patterns only partly overlapped with the canonical systematization in typical and atypical antipsychotics. Recent data-driven efforts have highlighted different systematizations of antipsychotics that were clinically informative, which is arguably the most important characteristic of such systematizations (49,50). As we detected significant differences between the two groups that, as we will lay out below, might be clinically informative, our neuroanatomical results support the existence of informative antipsychotical groupings beyond the canonical typical/atypical distinction.

Independent of substance groups, antipsychotics displayed stronger predicted relative binding values in association cortices than in sensory-motor cortices. These higher-order cortices share that they are involved in more complex cognitive functions such as the emotional appraisal of highly processed stimuli, self-reference, theory-of-mind and executive control (51–54). Especially higher-order cognitive faculties are relevantly disturbed in schizophrenia, and high predicted relative binding values for the drugs that restore these faculties in regions where they originate might suggest that their location of strong predicted binding is similarly their site of action. In this case, the patterning of relative predicted binding values of antipsychotics could be used as potential biomarkers for drug selection based on imaging findings, which would open a novel avenue of translating findings in basic neuroscience into clinical decision-making. For example, recent efforts have brought forth a set of potential intermediate phenotypes that differ in their specific functional connectivity alterations (55). Based on the distribution of predicted binding strengths, intermediate phenotypes characterized by impaired connectivity within default mode network regions (56) would be candidates for treatment with antipsychotics from the group we here represent by Olanzapine, while intermediate phenotypes characterized by impaired cortico-limbic interplay (57) might be candidates for treatment with antipsychotics we here represent by Haloperidol. Future studies could therefore investigate whether overlaps in drug distribution profiles with individual patient’s specific imaging-based alterations predict positive treatment outcomes.

Overall, most antipsychotics showed significant associations with disease-associated cortical thinning patterns in schizophrenia. Cortical thinning in schizophrenia is widespread and most pronounced bilaterally in temporal, insular and orbitofrontal areas (26). Importantly, the significant overlaps of regions with high predicted relative binding values and pronounced cortical thinning may, but must not necessarily, suggest that treatment effects and disease mechanisms overlap. Rather, it is a well-described phenomenon that use and dosage of antipsychotics are associated with cortical thinning, an effect than cannot be fully attributed to the relationship between cortical thickness and medication dose being mediated by underlying illness severity (58,59). The significant overlaps to predicted relative binding strengths indicate that antipsychotics directly act in regions where cortical thinning is more pronounced, strengthening the claim that antipsychotic use itself might contribute to cortical thinning beyond the effects of illness severity.

Importantly, such an effect cannot be described for subcortical structures, where several antipsychotics’ predicted relative binding profiles showed positive associations with schizophrenia-related volume changes. In subcortical structures, schizophrenia-associated changes are decreases in hippocampal, amygdala, thalamus and accumbens volume, and increases in caudate, putamen and pallidum volume (48). Compared to the cortex, evidence regarding relationships between subcortical volume alterations and schizophrenia remains less conclusive (48,60), although some studies point to associations between putamen volume increases and antipsychotic medication, which coincides with high predicted relative binding values for antipsychotics. The proposed differential effect of antipsychotics of cortical and subcortical morphology coincide with antipsychotics-associated basal ganglia perfusion increases and frontocortical perfusion decreases (61). Such differences between the effects on cortical and subcortical brain structure may be partly explained by underlying variations in tissue characteristics, such as specific vulnerabilities and cellular compositions. With regards to the effects of antipsychotics, the considerable difference in absolute D2 receptor densities between cortex and subcortex might be a relevant component of such underlying tissue characteristics (62,63).

Finally, the Canonical PLS analysis of the functional anatomy of drug distribution profiles and antipsychotic efficacy and tolerability allowed us to evaluate further functional implications of drug distribution profiles through investigating the respective loadings of component 2, that, while explaining comparatively modest amounts of variance in the respective datasets, still established a statistically significant relationship between the investigated antipsychotics’ clinical outcomes and their drug distribution profile-functional topic correlations. Foremost, the neuroanatomical patterning and rank of the component suggests that the established relationship is independent of the established substance groupings based on drug distribution profiles. This can be concluded as the first PLS component that captures a large amount of variance especially in drug distribution profile-topic correlations, but is not statistically significant, quite clearly delineates the two-group solution at each of its poles. The variance captured by the second, significant component, is therefore likely ubiquitous and independent of the substances’ specific grouping. Importantly, within the clinical loadings of component 2, efficacy and tolerability parameters are differentially coded, with higher values in efficacy columns indicating less drug effect on symptoms, and higher values in tolerability columns indicating more drug-associated side-effects, both in comparison to placebo. This is important to consider when interpreting the established association of clinical outcomes to the sensory-association axis, since the established link of association areas with clinical efficacy parameters cannot be interpreted as simply indicating association cortices mediating beneficial drug action and sensory-motor cortices mediating drug side-effects. Rather, the component establishes a relationship between the substance specific neuroanatomical pattern on the sensory-to-association axis, which is a fundamental property of the macro-scale organization of the human cerebral cortex (64), and the respective efficacy-tolerability characteristics of antipsychotic drugs. Substances that show better efficacy but worse tolerability are located towards the negative end that projects to sensorimotor and limbic areas, and drugs that show worse efficacy but better tolerability are located towards the positive end that projects to neocortical association areas. The driving tolerability parameters, “Akathisia” and “Use of antiparkinsonian medication”, which are motor-related side-effects, can thus sensibly be associated with motor cortices. Furthermore, the component might similarly suggest a ranking of importance of higher-order cortices in mediating beneficial treatment effects, as it specifically associates limbic rather than neocortical association areas with higher efficacy. On the clinical level, the component suggests that the same molecular interactions mediating especially motor side-effects are responsible for beneficial treatment outcome, which is consistent with binding at the D2 receptor being the primary determinant of antipsychotic effectiveness (65).

Of note, the results in this study are best understood as an investigation into established pharmacological models, as they do not incorporate more recent and experimental developments in pharmacological treatment of schizophrenia, such as recently developed approach of muscarinic agonism. Xanomeline-trospium, a muscarinic agonist, showed promising results in clinical trials (66), and metabolites-mediated partial agonism at muscarinic receptors has been discussed as an explanatory model for the unique effectiveness of Clozapine (67). Similarly, they do not directly cover glutamatergic or GABAergic theories of schizophrenia. Generally, brain tissue studies in schizophrenic patients showed morphological alterations in glutamatergic neurons (20) and disturbances in pre- and postsynaptic GABA metabolism (19). On the level of specific receptors, the glutamatergic NMDA receptor has received considerable attention due to its role in producing schizophrenia-like symptoms either through pharmacological agonism (68) or as a target of antibodies in autoimmune diseases (69,70). As KiDB contained no affinity data for the aforementioned receptors in the investigated drugs, direct investigations of potential contributions of GABAergic or glutamatergic to drug distribution profiles were not possible.

There are several limitations to consider when interpreting this study. First, there can be substantial variation of Ki values reported in KiDB for the same ligand-target interaction across studies. We aim to ameliorate this effect through using the respective median Ki values in case of multiple studies reporting the same interaction. Additionally, as the coverage of substance-ligand interactions varies between drugs, missing Ki values in receptor-drug pairs are heterogeneously distributed. We treat missing values as no relevant ligand-drug interaction, but it is not guaranteed that missing data represents the true absence of interaction. Furthermore, we want to emphasize that Ki values reflect molecular affinities under laboratory conditions, making them at best an uncertain proxy for in-vivo receptor occupancy, thereby limiting possibilities of making direct claims about drug effects realized in the brain. Second, the PET images that form the chemoarchitectural basis for drug distribution profile calculation are normative aggregate maps from a population for which past medical history or past intake of psychopharmacological substances was not available. There is evidence that treatment with antipsychotics itself alters receptor expression in the brain (71), which is an effect we cannot capture in our analyses. Furthermore, we want to highlight that we can consider only relative, but not absolute, protein densities in calculating drug distribution profiles. Estimating absolute regional protein densities using PET imaging is inherently difficult (72), and the original PET resource largely reports Binding Potential (BPnd) and Standardized Uptake Value Ration (SUVR) measures that cannot be directly compared, hence necessitating the conversion to comparable relative density values through z-scoring across regions within the same tracer. The relative nature might lead to overestimating the contribution of sparsely expressed proteins, and to underestimating the contribution of highly expressed proteins. Once available, future studies should use absolute protein densities to then calculate predicted drug binding strengths, omitting the qualifying ‘relative’ we have to use to describe our results.

In sum, our study presents a thorough investigation and characterization of the neuroanatomical correlates of antipsychotics treatment, based on their multidimensional affinities and the brain’s chemoarchitecture. The generated drug distribution profiles establish novel relationships between antipsychotic treatment and the underlying cortical and functional characteristics of the neural substrate they target, connect fundamental neuroanatomical organization to the clinical efficacy-tolerability trade-off, provide evidence towards the effects of antipsychotics on cortical and subcortical morphology, and could even present as an interesting candidate biomarker for personalized drug selection in future studies.

## Ethics declaration

This study re-analysed previously published open-access data. No subject-level data was used. It was approved by the ethics committee of the medical faculty, University of Tübingen, Germany (Project Number 492/2024BO2).

## Acknowledgements

B.H. acknowledges funding from the Max Planck School of Cognition’s Clinician Scientist programme. T.K. acknowledges funding from the Research Council of Norway (#323961) and the European Research Council (ERC CoG, #101086793, HealthyMom). S.L.V. acknowledges funding from the Max Planck Society (Lise Meitner excellence programme), the Jacobs Foundation, the Hector Fellow Academy (Research Career Development Award) and the Helmholtz International BigBrain Analytics and Learning Laboratory (HIBALL).

## Author contributions

BH: Conceptualization, Data curation, Formal analysis, Investigation, Methodology, Validation, Visualization, Writing - Original Draft, Writing - Review & Editing; DW: Investigation, Writing - Review & Editing; TK: Resources, Software, Writing - Review & Editing; SLV: Resources, Software, Writing - Review & Editing;

## Code and data availability

PET-derived NTRM maps can be accessed through https://netneurolab.github.io/neuromaps/. Access to the remaining open-access resources is described in the respective subparagraphs of the methods section. Code and other resources to reproduce the main figure results are available at https://github.com/bhaenisch/nchem_antipsychotics_anatomical/.

## Supplementary figure legends

**Supplementary Figure 1.**
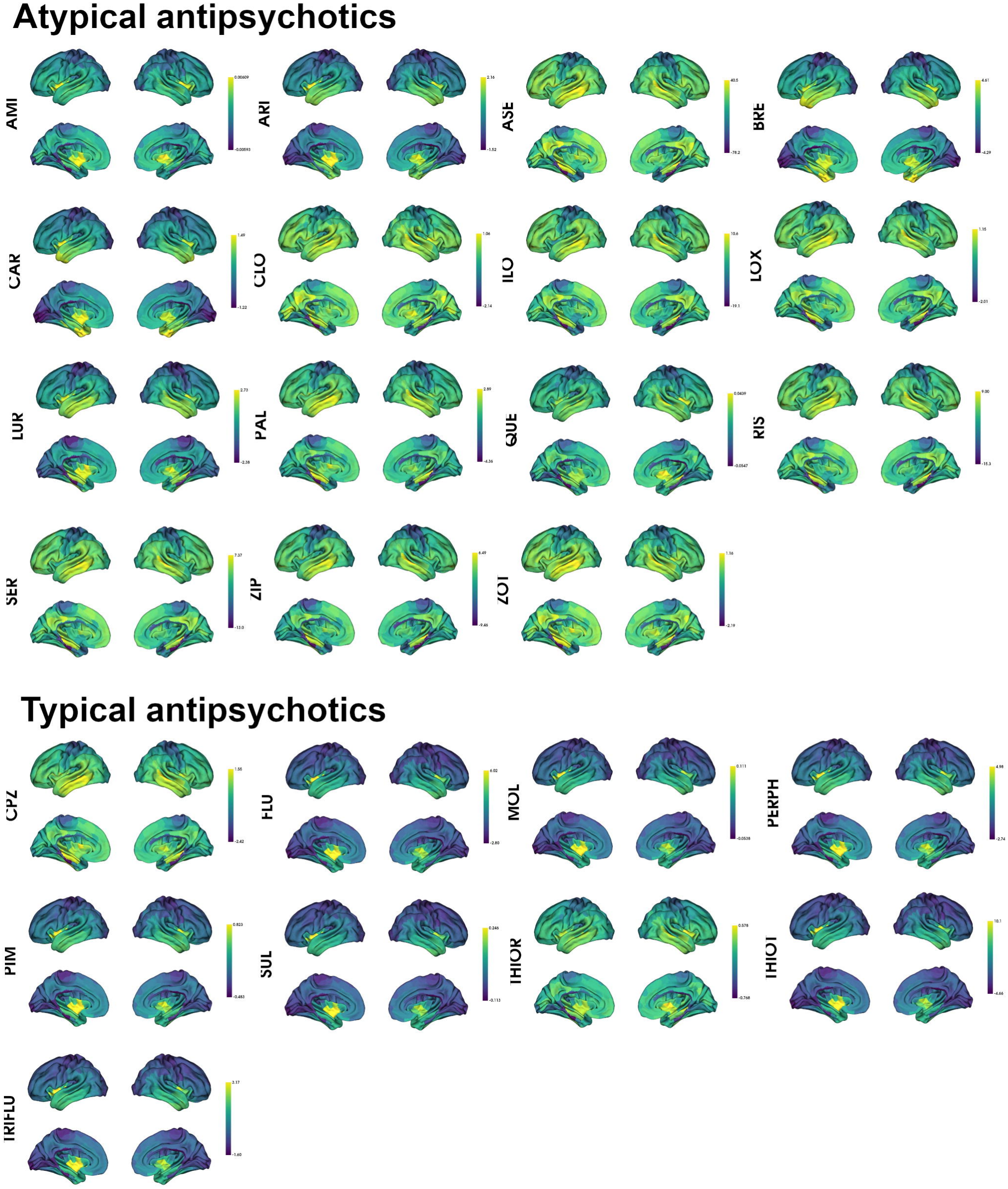
Display of cortical predicted relative binding strengths of atypical and typical antipsychotics.

**Supplementary Figure 2.**
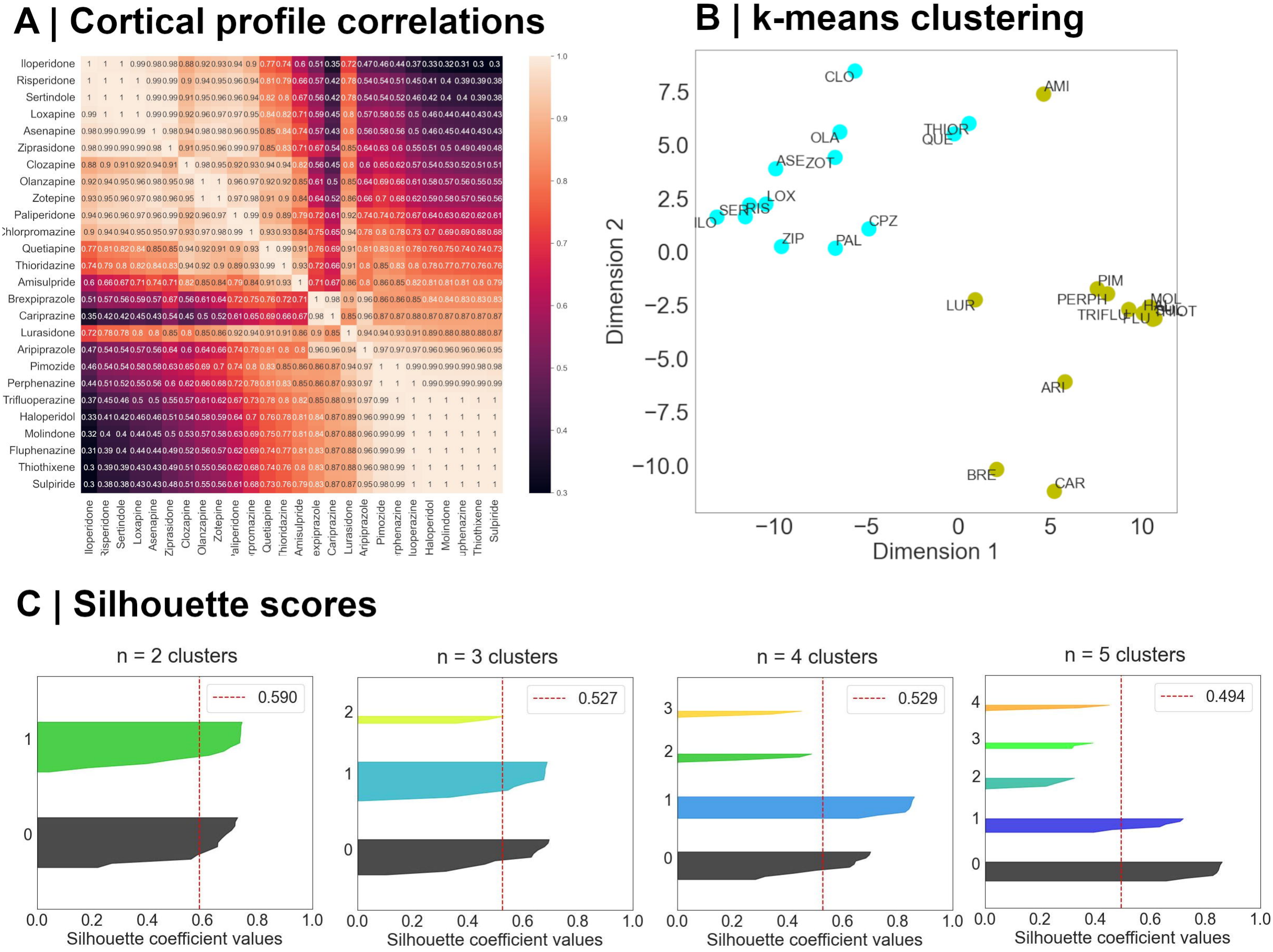
Cortical profile-based substance grouping. A: Spearman rank correlations between cortical drug distribution profiles of 26 antipsychotics. B: *k*-means clustering solution with two centroids of parcel-wise cortical drug distribution profiles of 26 antipsychotics. C: Silhouette score-based k-means clustering quality evaluation of solutions with two to five pre-specified centroids.

**Supplementary Figure 3.**
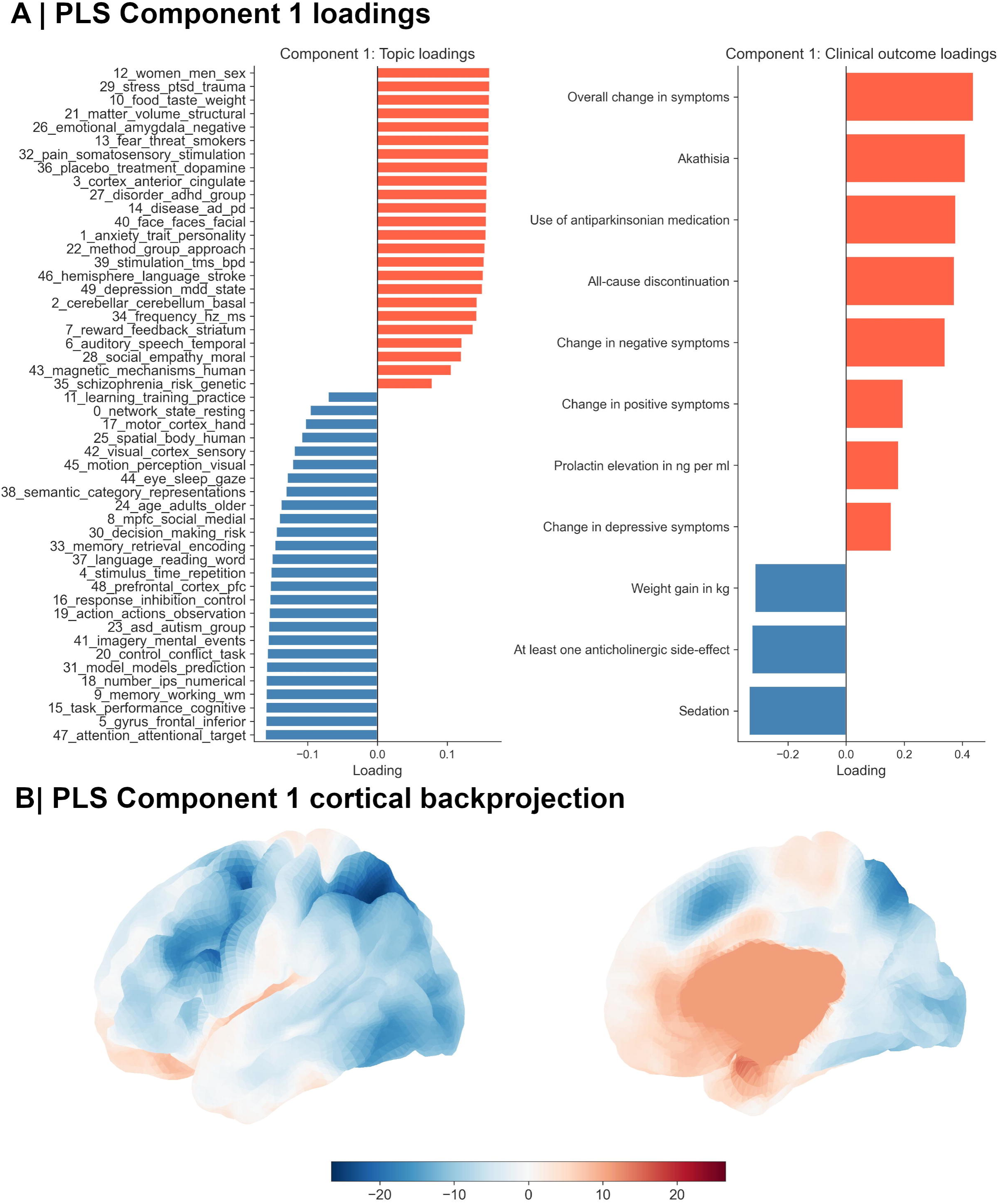
Canonical PLS Component 1 investigation. B: Loadings of functional topic correlations and clinical efficacy and tolerability parameters on Component 1. Positive loadings are displayed in red, negative loadings are displayed in blue. C: Backprojection of Component 1 to the cortical surface as a sum of component loading-weighted topic-based activation maps.

